# Can Tendon Indentation Replace Joint Rotation for Quantifying Muscle Stretch in Routine Clinical Tests? A Computational Analysis

**DOI:** 10.64898/2026.12.29.777353

**Authors:** Aryan Ashok Jadhav, William Zev Rymer, Sungjin Bae

**Author notes:** **Corresponding author** Sungjin Bae Department of Physical Medicine and Rehabilitation, Northwestern University Feinberg School of Medicine, 710 N. Lake Shore Drive, Suite 1022, Chicago, IL 60611, USA.

## Abstract

Following injury to the brain or spinal cord, increased stretch reflex excitability can contribute to spasticity. Clinical assessment of stretch reflex excitability requires joint rotation to induce muscle stretch, but the robotic devices used for precise quantification remain impractical for routine use. Tendon indentation may provide a simpler alternative by inducing localized musculotendon unit (MTU) stretch without joint movement, yet its biomechanical equivalence to joint rotation has not been established computationally. Using a validated OpenSim upper-extremity musculoskeletal model, we quantified the relationship between distal biceps tendon indentation (0–20 mm) and elbow joint rotation (120°–150°) across five forearm postures spanning 90° supination to 90° pronation. The indentation–rotation relationship was initially nonlinear and became approximately linear at greater indentation depths, with 20 mm indentation corresponding to approximately 10.9° of elbow rotation. Across forearm postures, the equivalent rotation ranged from 10.3° to 12.1°, while the two modeled biceps heads produced identical mappings. These findings provide a computational basis for using tendon indentation as a biomechanical surrogate for joint rotation to quantify muscle stretch during stretch-reflex assessment.

## 1. Introduction

Accurate quantification of stretch reflex excitability is central to standard neurological assessment. Clinically, this is tested by inducing a rapid stretch of the musculotendon unit (MTU) typically through joint rotation or a tendon tap. Currently, widely used manual rating scales are subjective and lack sensitivity and inter-rater reliability (Pandyan et al., 1999; Fleuren et al., 2010). Robotic devices capable of delivering controlled joint rotations have been developed (Grimaldi et al., 2008; Zhang et al., 2009; Dehem et al., 2017; Plantin et al., 2019; Sin et al., 2019), but they are often too bulky and expensive for routine clinical use.

Controlled tendon indentation has emerged as a potential alternative (Chardon et al., 2014). Using a linear actuator, a controlled displacement is applied to the tendon to produce a consistent MTU stretch, followed by a rapid tap that routinely elicits a quantifiable, reproducible stretch reflex response once the reflex threshold is reached.

The kinematic relationship between joint rotation and MTU stretch is well established across various measurement modalities (Murray et al., 2000; Pappas et al., 2002; Blemker et al., 2005; Stevens et al., 2014; Li and Tong, 2016). Conversely, the kinematic mapping for tendon indentation, how a given indentation depth relates to an equivalent joint angle, has been explored in only one in vivo study (Chardon et al., 2015). That study reported that 20 mm of distal biceps tendon indentation produces approximately 15° of equivalent elbow rotation, with a near-linear relationship over half the indentation range. However, two gaps remain unaddressed.

First, a computational validation of the indentation–rotation mapping has not yet been performed. In vivo ultrasound captures the composite response of the entire limb cross-section, including the skin and subcutaneous adipose tissue that lie superficial to the tendon. These compliant layers absorb a fraction of the applied indentation before stress reaches the underlying tendon, altering both the effective slope and the apparent transition depth. Computational modeling can exclude these confounding factors, thereby isolating the intrinsic, biomechanical MTU response.

Second, the influence of forearm rotation posture on this mapping is unknown. The previous study examined only a neutral forearm position (Chardon et al., 2015). Because muscle moment arms and tendon geometry change substantially with pronation–supination (Murray et al., 1995), forearm posture may systematically alter how a given indentation depth translates into MTU stretch. This question is clinically important: stroke patients frequently maintain their affected arm in a pronated or flexed posture, and a reliable assessment tool must perform consistently across these differing configurations.

To address these gaps, we used a validated OpenSim musculoskeletal model to (1) establish the intrinsic, kinematic relationship between tendon indentation depth and equivalent joint rotation angle by isolating the MTU response from soft-tissue interference, and (2) determine how forearm posture modulates this mapping across a clinically relevant range from 90° supination to 90° pronation in 45° increments.

## 2. Methods

### 2.1. Simulation environment

All simulations were performed in OpenSim 4.0 using a validated upper-extremity musculoskeletal model previously benchmarked across multiple biomechanical tasks (Saul et al., 2015; McFarland et al., 2019). The model includes anatomically realistic musculoskeletal geometry with distinct paths for the long (BIClong) and short (BICshort) heads of the biceps brachii, enabling precise MTU length computation under each simulated condition.

### 2.2. Experimental design

MTU kinematics of the biceps brachii were evaluated under two stretching paradigms: joint rotation and tendon indentation. Both paradigms were applied across five discrete forearm rotational postures: 90° supination, 45° supination, 0° (neutral), 45° pronation, and 90° pronation. To isolate the effects of elbow and forearm configurations, shoulder posture was fixed at 10° abduction and 10° flexion throughout all simulations. The three-phase computational framework is illustrated in Fig. 1.

**Fig. 1.**
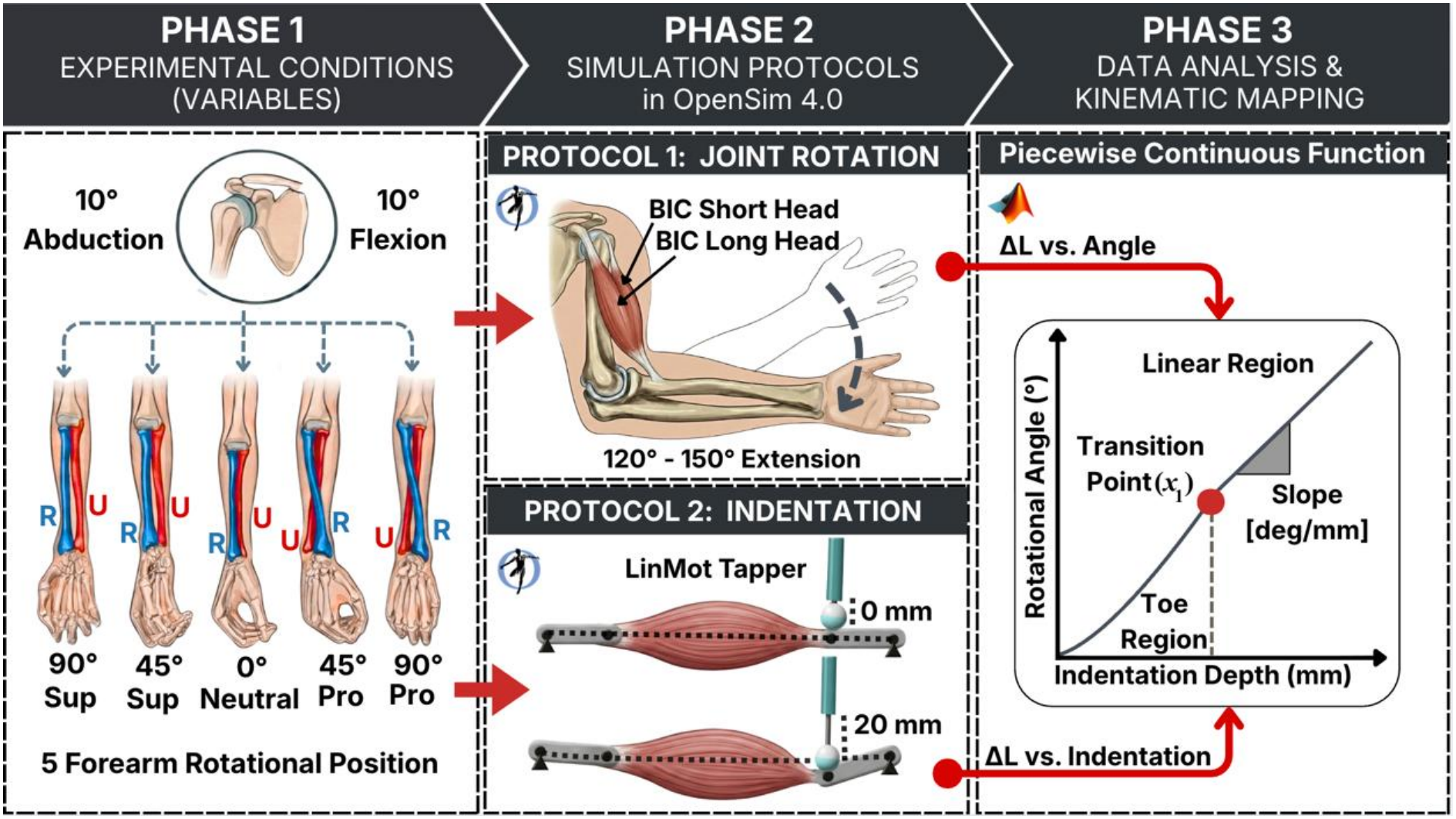
Overview of the three-phase computational framework used to map tendon indentation to equivalent joint rotation. Phase 1 defines the experimental configuration, including a fixed shoulder posture (10° abduction, 10° flexion) and five forearm positions spanning 90° supination to 90° pronation (R: radius, U: ulna). Phase 2 applies two different mechanical inputs to induce musculotendon unit (MTU) length changes (Δ*L*) in BIClong and BICshort. In the joint-rotation protocol, the elbow was rotated from 120° to 150°, whereas in the tendon-indentation protocol, the distal biceps tendon was indented from 0 to 20 mm while the elbow was fixed at 120°. Phase 3 matches the MTU length changes produced by tendon indentation with those produced by joint rotation. The joint angle producing the same MTU length change at each indentation depth was defined as the equivalent joint rotation. This relationship was characterized using a piecewise continuous function consisting of a nonlinear toe region, a transition point (*x*_1_), and a linear region.

### 2.3. Protocol 1: joint rotation-induced MTU stretch

In the joint rotation protocol, the elbow was extended from 120° to 150° (30° range). The 120° starting angle matched the fixed elbow position in Protocol 2, providing a common biomechanical reference. This moderately flexed position lies within a functionally relevant range where the biceps exhibits angle-dependent flexion moment arms (Murray et al., 1995). The 150° upper limit provided a 30° rotation range, exceeding the ~15° equivalent rotation previously attributed to 20 mm indentation in vivo (Chardon et al., 2015), ensuring coverage of the full indentation-equivalent stretch range. MTU lengths for BIClong and BICshort were computed at each elbow angle, and MTU stretch (Δ*L*) was defined relative to the 120° reference state.

### 2.4. Protocol 2: tendon indentation-induced MTU stretch

In the tendon indentation protocol, the elbow was fixed at 120°. A virtual tendon tapper, modeled after the validated LinMot linear actuator (Chardon et al., 2015), applied a transverse displacement to the distal biceps tendon at the musculotendinous junction. The indentation progressed from 0 mm (initial tendon contact) to 20 mm at a constant rate of 5 mm/s. Correspondingly, Δ*L* for both heads was calculated relative to 0 mm baseline (initial tendon contact).

### 2.5. Kinematic mapping and data analysis

Indentation–rotation maps were constructed by matching equivalent percent Δ*L* relative to the initial MTU length across both paradigms. Paired values of indentation depth (*x*) and equivalent rotation (*θ*) producing identical percent stretch were sampled at 100 points via linear interpolation. The resulting indentation–rotation relationship was fitted with a piecewise continuous function (Eq. (1)) using nonlinear least-squares optimization:

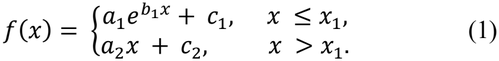

This formulation captures two key biomechanical features: the transition point *x*_1_, which marks the onset of the linear region, and the linear-region slope *a*_2_ (°/mm), which defines the indentation-to-rotation conversion factor.

Remaining coefficients were treated as auxiliary fitting parameters. Primary outcomes included the magnitude of MTU stretch (Δ*L*) and the resulting indentation–rotation mappings, alongside their associated parameters: the transition point (*x*_1_) and slope (*a*_2_). These metrics were evaluated across all simulated forearm postures to determine the overall robustness of the mapping.

## 3. Results

### 3.1. Differential percent MTU stretch across biceps heads

Under both stretching paradigms, BICshort exhibited greater percent MTU stretch than BIClong across all forearm postures (Fig. 2). During joint rotation (Fig. 2A), percent MTU stretch was greatest at 90° supination for both heads (BICshort: 5.25%; BIClong: 4.26%) and smallest at 90° pronation (BICshort: 3.20%; BIClong: 2.64%). During 20-mm tendon indentation (Fig. 2B), percent MTU stretch decreased from 90° supination (BICshort: 2.39%; BIClong: 1.94%) to 90° pronation (BICshort: 1.48%; BIClong: 1.22%).

**Fig. 2.**
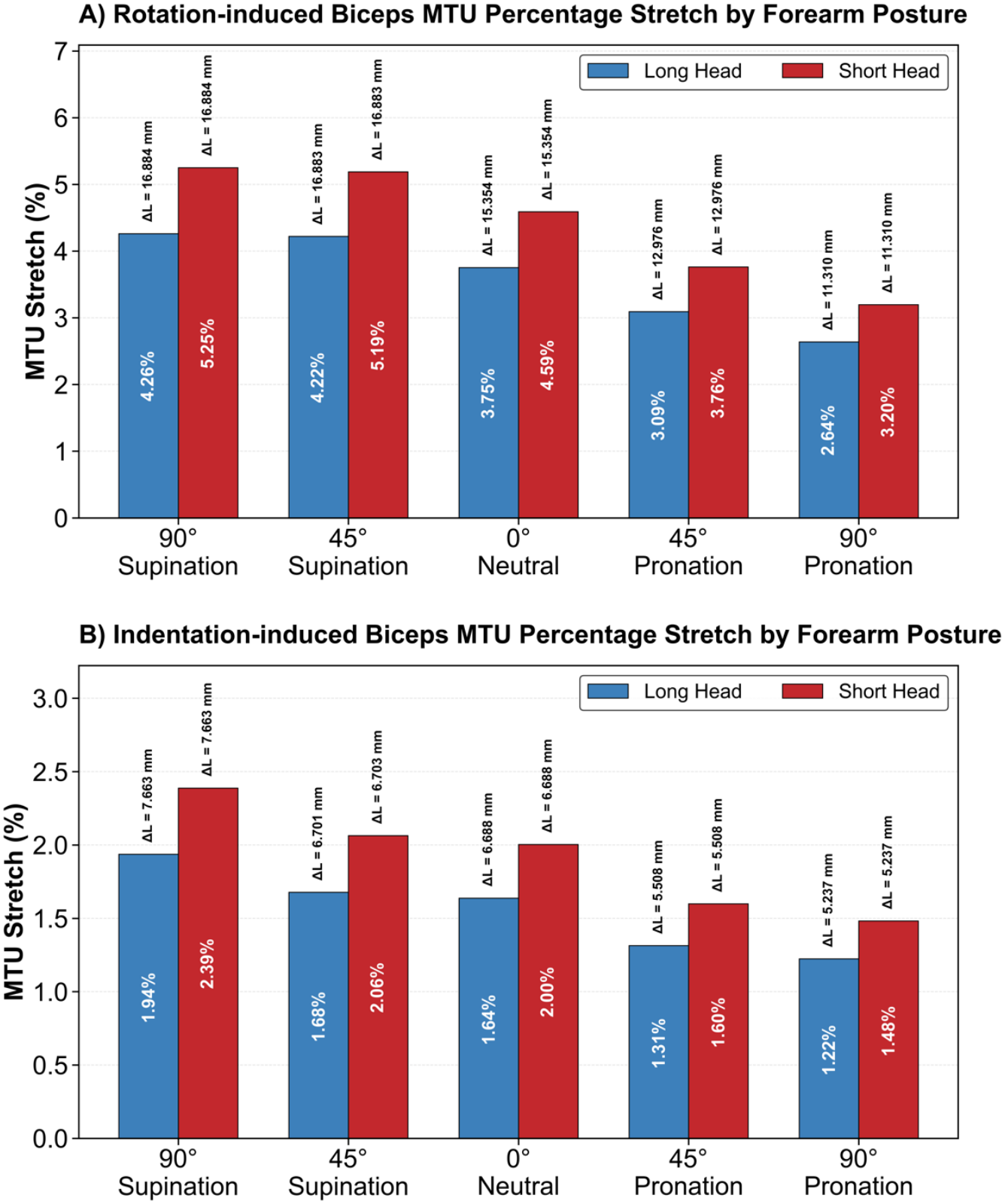
Biceps brachii MTU stretch across forearm postures. Percent MTU stretch in BIClong and BICshort was compared across forearm postures for the two simulation protocols: (A) elbow extension from 120° to 150° and (B) distal biceps tendon indentation from 0 to 20 mm with the elbow fixed at 120°. Values within the bars indicate percent stretch relative to the reference configuration (120° elbow angle for rotation; 0 mm for indentation), whereas values above each bar pair indicate the corresponding absolute MTU length change (Δ*L*, mm). Because the baseline MTU length (*L*_0_) varies with forearm posture, near-identical Δ*L* values (e.g., 16.88 mm at 90° and 45° supination in panel A) can yield slightly different percent stretch.

### 3.2. Biceps head-independent mapping and posture-dependent variation

Although percent MTU stretch differed between BIClong and BICshort, both heads produced identical absolute MTU length-change curves and identical indentation–rotation mappings across all forearm postures. Therefore, a single representative set of curves is shown in Fig. 3, and the corresponding mapping parameters are reported in Table 1. Cross-posture means were 16.44 ± 0.38 mm for the transition point *x*_1_, 0.99 ± 0.05 °/mm for the linear-region slope *a*_2_, and 10.93 ± 0.73° for the equivalent rotation at 20 mm indentation. The identical mapping parameters indicate that BIClong and BICshort produced the same indentation–rotation relationship at each tested forearm posture.

**Fig. 3.**
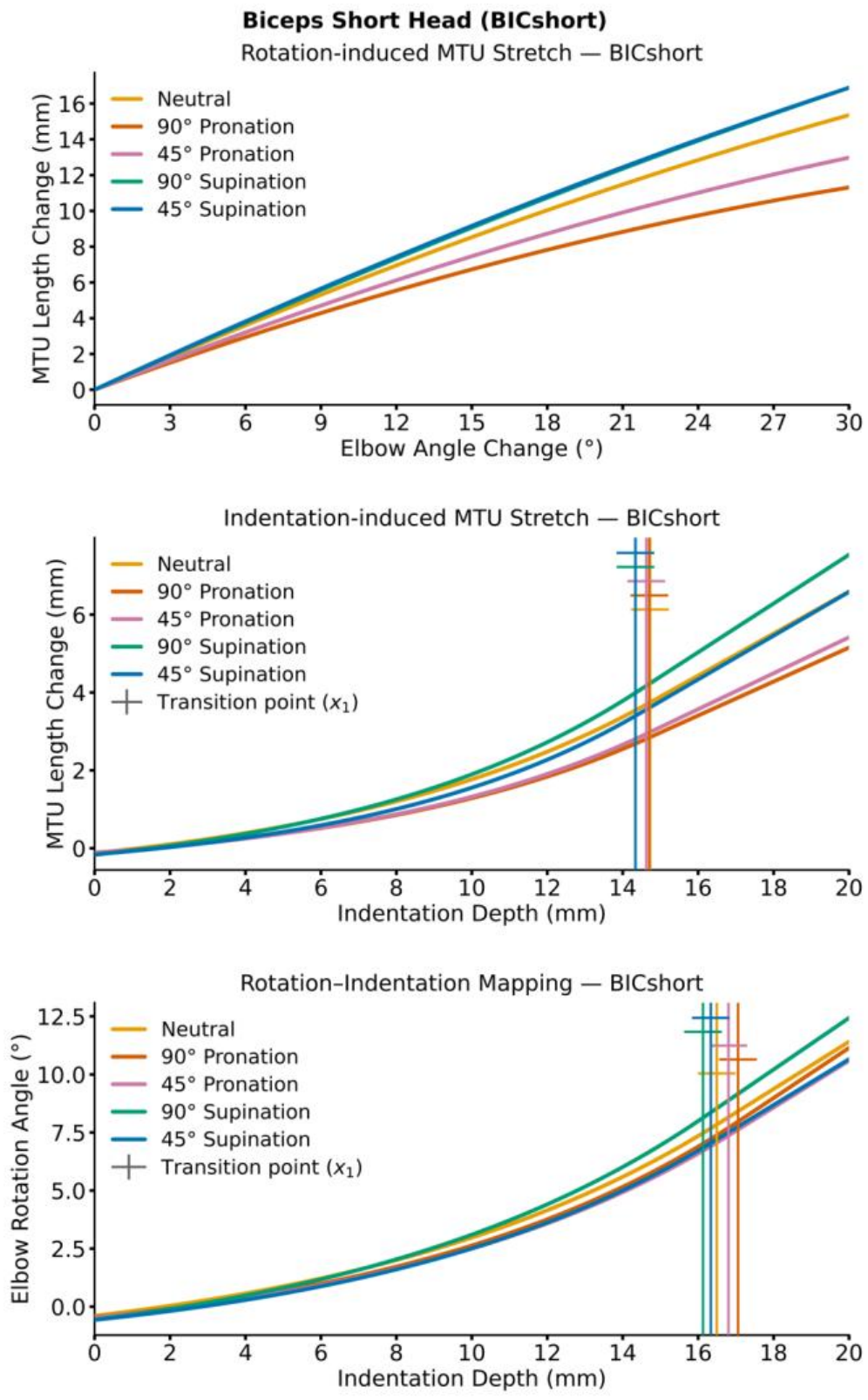
Indentation–rotation mapping based on matched MTU stretch across forearm postures. (A) Rotation-induced MTU stretch as a function of joint rotation. (B) Indentation-induced MTU stretch as a function of indentation depth. (C) Indentation–rotation mappings obtained by matching equivalent MTU stretch between two protocols. Solid curves represent the optimized piecewise continuous model, capturing the initial nonlinear region and subsequent linear region. In (B) and (C), crosshair markers denote the transition point (x1) for each forearm posture, with the vertical component indicating x1 on the abscissa and the horizontal component indicating the corresponding fit value on the ordinate. Because BIClong and BICshort produced numerically identical mapping curves and transition points across all forearm postures, only BICshort is shown.

**Table 1.** Posture-specific parameters of the indentation–rotation mapping shared by BICshort and BIClong.

| Forearm posture | Transition point, *x*<sub>1</sub> (mm) | Linear slope, *a*<sub>2</sub> (°/mm) | Equivalent rotation at 20 mm indentation (°) |
|---|---|---|---|
| 90° supination | 15.98 | 1.06 | 12.09 |
| 45° supination | 16.20 | 0.94 | 10.36 |
| 0° neutral | 16.41 | 0.97 | 11.09 |
| 45° pronation | 16.68 | 0.96 | 10.29 |
| 90° pronation | 16.94 | 1.03 | 10.82 |
| Mean ± SD | 16.44 ± 0.38 | 0.99 ± 0.05 | 10.93 ± 0.73 |

For both biceps heads, forearm posture introduced posture-dependent variation in the indentation–rotation mapping. Equivalent rotation at 20 mm ranged from 10.29° at 45° pronation to 12.09° at 90° supination, a total spread of 1.8° across 180° of forearm rotation.

## 4. Discussion

This study established a computational relationship between distal biceps tendon indentation and equivalent elbow joint rotation as a framework for quantitative stretch-reflex assessment. Two principal findings emerged. First, the kinematic mapping between indentation–rotation was nonlinear, with 20 mm of tendon indentation corresponding to 10.9° of elbow rotation. Second, this mapping varied with forearm posture, with equivalent rotation at 20 mm ranging from 10.3° to 12.1° across the five tested postures.

### 4.1. Intrinsic indentation–rotation mapping and comparison with experimental data

The indentation–rotation mapping exhibited an initial nonlinear region up to a mean transition point at 16.4 mm, followed by a linear region with a slope near 1°/mm across forearm postures. During 30° of elbow extension, the predicted 15.4-mm MTU length change closely matched the ~15-mm biceps tendon displacement estimated from Murray et al. (1995). In contrast, the indentation–rotation mapping differed from prior in vivo ultrasound measurements: 20 mm of indentation corresponded to 10.9° of rotation, lower than the ~15° reported in the previous ultrasound study (Chardon et al., 2015). This lower equivalent rotation reflects differences in both components of mapping. Our model produced a larger MTU change during 30° rotation (~15.4 vs. 10.6 mm) but a slightly smaller change during 20 mm indentation (~6.7 vs. 7.2 mm). Thus, a smaller indentation-induced change was matched against a larger rotation-induced change, resulting in a smaller equivalent rotation. This difference may reflect how musculotendon deformation was quantified. Ultrasound tracks displacement of a local tissue region, and biceps length change is regionally non-uniform (Pappas et al., 2002), so it may not directly represent length change along the whole MTU. Anatomical structures absent from the isolated MTU model may also contribute. Coupling of the distal biceps tendon with the lacertus fibrosus and surrounding fascia has been shown to influence biceps mechanics during elbow flexion and forearm supination (Snoeck et al., 2021), although its effect on indentation-induced MTU length change has not been quantified.

Rotation-induced MTU length change increased monotonically with elbow angle, consistent with the angle-dependent biceps moment arm reported previously (Murray et al., 1995). In contrast, indentation produced a nonlinear increase in MTU length because transverse displacement increased the effective tendon path length, with progressively greater lengthening at deeper indentation depths. This nonlinearity was largely preserved when indentation-induced MTU length change was mapped to equivalent rotation. A nonlinear indentation response was also observed in the previous in vivo ultrasound study (Chardon et al., 2015). The presence of a similar pattern in the current model, despite the absence of superficial tissues, suggests that musculotendon geometry itself can contribute to this nonlinearity, although superficial tissues may further modify the response in vivo.

### 4.2. Effect of forearm posture

Forearm posture changed the indentation–rotation mapping, with equivalent rotation at 20 mm indentation ranging from 10.3° to 12.1° across the five tested postures. Both rotation- and indentation-induced MTU length changes generally decreased from 90° supination to 90° pronation, with similar overall relative reductions of ~33% and ~32%, respectively. However, their change at intermediate postures differed. From 90° to 45° supination, rotation-induced MTU length change remained nearly unchanged while indentation-induced length change decreased by ~13%, reducing the equivalent rotation from 12.1° to 10.4°. In contrast, from 45° supination to neutral, indentation-induced length change remained nearly unchanged while rotation-induced length change decreased by ~9%, increasing the equivalent rotation from 10.4° to 11.1°. Thus, despite the general decrease in both MTU responses from supination to pronation, equivalent rotation did not follow a consistent directional trend across forearm postures.

### 4.3. Biceps head-independent mapping

The indentation–rotation mapping was identical for BIClong and BICshort because both heads showed the same absolute MTU length changes under matched elbow rotation and tendon indentation. The ~21–23% greater percent MTU length change in BICshort reflects its shorter baseline MTU length rather than greater absolute lengthening. The identical mapping also reflects the present model, in which BIClong and BICshort share the same distal insertion. This differs from anatomical studies showing distinct insertion sites on the radial tuberosity, with the short head inserting more distally and anteriorly than the long head (Jarrett et al., 2012). Whether this anatomical difference produces different MTU length changes during elbow rotation has yet to be determined.

### 4.4. Clinical implications and future directions

By representing tendon indentation as an equivalent elbow rotation, the present mapping provides a joint-angle scale for this localized mechanical input. Beyond the transition point, the ~1°/mm slope provides a simple conversion for additional indentation depth. Unlike instrumented joint-rotation paradigms, which require limb movement together with control of joint position and alignment, tendon indentation can be applied while the joint remains stationary. This framework may support the development of more compact instrumented approaches for quantitative stretch-reflex assessment.

Several questions remain before clinical translation. Whether the observed 1.8° variation across forearm postures is clinically negligible, and whether tendon indentation improves the accuracy, reliability, or feasibility of stretch-reflex assessment relative to controlled joint rotation, remain to be determined experimentally. Beyond the anatomical simplifications noted above, the present model represents a single generic anatomy and does not capture inter-individual variation in musculotendon geometry or surrounding soft tissues. Thus, the resulting mapping should be interpreted as a computational reference rather than a patient-specific calibration. Whether a similar indentation–rotation relationship can be established at other clinically accessible tendons, such as the Achilles tendon, also warrants investigation. Future work should validate the mapping directly in vivo across individuals.

## CRediT authorship contribution statement

AAJ: Methodology, Software, Investigation, Formal analysis, Visualization, Writing – original draft.

WZR: Conceptualization, Funding acquisition, Resources, Supervision, Writing – review & editing.

SB: Conceptualization, Methodology, Project administration, Supervision, Writing – review & editing.

## Data availability

The datasets used and analyzed during the current study are available from the corresponding author upon reasonable request.

## Declaration of generative AI and AI-assisted technologies in the manuscript preparation process

During the preparation of this work, the authors used Gemini (Google) and Claude (Anthropic) for checking grammatical errors, improving the linguistic clarity of the manuscript, and assisting with the preparation of Figure 1. The authors reviewed and edited the output as needed and take full responsibility for the content of the published article.

## References

Blemker, S.S., Pinsky, P.M., Delp, S.L., 2005. A 3D model of muscle reveals the causes of nonuniform strains in the biceps brachii. Journal of Biomechanics 38, 657–665. 10.1016/j.jbiomech.2004.04.009

Chardon, M.K., Dhaher, Y.Y., Suresh, N.L., Jaramillo, G., Rymer, W.Z., 2015. Estimation of musculotendon kinematics under controlled tendon indentation. Journal of Biomechanics 48, 3568–3576. 10.1016/j.jbiomech.2015.07.024

Chardon, M.K., Rymer, W.Z., Suresh, N.L., 2014. Quantifying the deep tendon reflex using varying tendon indentation depths: applications to spasticity. IEEE Transactions on Neural Systems and Rehabilitation Engineering 22, 280–289. 10.1109/TNSRE.2014.2299753

Dehem, S., Gilliaux, M., Lejeune, T., Detrembleur, C., Galinski, D., Sapin, J., Vanderwegen, M., Stoquart, G., 2017. Assessment of upper limb spasticity in stroke patients using the robotic device REAplan. Journal of Rehabilitation Medicine 49, 565–571. 10.2340/16501977-2248

Fleuren, J.F.M., Voerman, G.E., Erren-Wolters, C.V., Snoek, G.J., Rietman, J.S., Hermens, H.J., Nene, A.V., 2010. Stop using the Ashworth Scale for the assessment of spasticity. Journal of Neurology, Neurosurgery and Psychiatry 81, 46–52. 10.1136/jnnp.2009.177071

Grimaldi, G., Lammertse, P., Van Den Braber, N., Meuleman, J., Manto, M., 2008. A new myohaptic device to assess wrist function in the lab and in the clinic — the Wristalyzer, in: Proceedings of the 8th International IFAC Symposium on Biological and Medical Systems. Springer, Berlin, pp. 33–42. 10.1007/978-3-540-69057-3_4

Jarrett, C.D., Weir, D.M., Stuffmann, E.S., Jain, S., Miller, M.C., Schmidt, C.C., 2012. Anatomic and biomechanical analysis of the short and long head components of the distal biceps tendon. Journal of Shoulder and Elbow Surgery 21, 942–948. 10.1016/j.jse.2011.04.030

Li, L., Tong, R.K., 2016. Combined ultrasound imaging and biomechanical modeling to estimate triceps brachii musculotendon changes in stroke survivors. BioMed Research International 2016, 5275768. 10.1155/2016/5275768

McFarland, D.C., McCain, E.M., Poppo, M.N., Saul, K.R., 2019. Spatial dependency of glenohumeral joint stability during dynamic unimanual and bimanual pushing and pulling. Journal of Biomechanical Engineering 141, 051006. 10.1115/1.4043035

Murray, W.M., Buchanan, T.S., Delp, S.L., 2000. The isometric functional capacity of muscles that cross the elbow. Journal of Biomechanics 33, 943–952. 10.1016/S0021-9290(00)00051-8

Murray, W.M., Delp, S.L., Buchanan, T.S., 1995. Variation of muscle moment arms with elbow and forearm position. Journal of Biomechanics 28, 513–525. 10.1016/0021-9290(94)00114-J

Pandyan, A.D., Johnson, G.R., Price, C.I.M., Curless, R.H., Barnes, M.P., Rodgers, H., 1999. A review of the properties and limitations of the Ashworth and modified Ashworth Scales as measures of spasticity. Clinical Rehabilitation 13, 373–383. 10.1191/026921599677595404

Pappas, G.P., Asakawa, D.S., Delp, S.L., Zajac, F.E., Drace, J.E., 2002. Nonuniform shortening in the biceps brachii during elbow flexion. Journal of Applied Physiology 92, 2381–2389. 10.1152/japplphysiol.00843.2001

Plantin, J., Pennati, G.V., Roca, P., Baron, J.-C., Laurencikas, E., Weber, K., Godbolt, A.K., Borg, J., Lindberg, P.G., 2019. Quantitative assessment of hand spasticity after stroke: imaging correlates and impact on motor recovery. Frontiers in Neurology 10, 836. 10.3389/fneur.2019.00836

Saul, K.R., Hu, X., Goehler, C.M., Vidt, M.E., Daly, M., Velisar, A., Murray, W.M., 2015. Benchmarking of dynamic simulation predictions in two software platforms using an upper limb musculoskeletal model. Computer Methods in Biomechanics and Biomedical Engineering 18, 1445–1458. 10.1080/10255842.2014.916698

Sin, M., Kim, W., Cho, K., Paik, N.-J., 2019. Isokinetic robotic device to improve test-retest and inter-rater reliability for stretch reflex measurements in stroke patients with spasticity. Journal of Visualized Experiments 148, e59814. 10.3791/59814

Snoeck, O., Coupier, J., Beyer, B., Salvia, P., Lefèvre, P., Van Sint Jan, S., Rooze, M., Feipel, V., 2021. The biomechanical role of the lacertus fibrosus of the biceps brachii muscle. Surgical and Radiologic Anatomy 43, 1587–1594. 10.1007/s00276-021-02739-0

Stevens, D.E., Smith, C.B., Harwood, B., Rice, C.L., 2014. In vivo measurement of fascicle length and pennation of the human anconeus muscle at several elbow joint angles. Journal of Anatomy 225, 502–509. 10.1111/joa.12233

Zhang, L.-Q., Park, H.-S., Ren, Y., 2009. Shoulder, elbow and wrist stiffness in passive movement and their independent control in voluntary movement post stroke, in: Proceedings of the IEEE International Conference on Rehabilitation Robotics. IEEE, pp. 562–567. 10.1109/ICORR.2009.5209489

